# PyGAGE: A python package for generally applicable gene set enrichment

**DOI:** 10.64898/2026.12.08.772017

**Authors:** Andra Buchan, Simran Malik, Jose L Figueroa, Cory R. Brouwer, Richard Allen White

## Abstract

**Motivation:** Gene set enrichment analysis (GSEA) is a fundamental computational analysis across multiple disciplines (e.g., genomics and multi-omics). It statistically tests whether a set of genes, a pathway, or whether a gene ontology is significant between comparators (e.g., a disease). The original Generally Applicable Gene-set Enrichment (GAGE), an implementation in R, is one of the most cited and highly utilized tools for statistical gene-set comparisons. While R is still widely adopted, Python outnumbers global users for data science, bioinformatics, and computational biology. Thus, we present PyGAGE, a Python implementation of GAGE for GSEA, via a flexible access, easy install, via command-line interface (CLI), importable Python module, and graphical representations.

**Results:** PyGAGE provides a pure Python implementation of GAGE R that is flexible, easy to install, and reproduces to machine precision (∼1 x 10^15^) across all output columns and returns identical gene-set rankings for benchmarked datasets. PyGAGE includes support for DESeq2, EdgeR, Limma, pre-ranked, AnnData, and raw matrix data inputs, and natively tables in a highly robust manner while retrieving gene sets from KEGG, Go, Reactome and MiSegDB for any organism. PyGAGE also provides in-house visualization tools and multi-threading for shared/HPC environments. The implementation of GAGE in Python will allow for a seamless integration of GAGE within Python workflows and pipelines.

**Availability and implementation:** PyGAGE is written in Python and is under a Creative Commons Attribution NonCommercial (CC-BY-NC-4.0) license. The source code for PyGAGE is freely available to academics at https://github.com/raw-lab/pygage. PyGAGE is compatible with Python3 on MacOSX and Linux operating systems. It installed easily with a single Python pip command: pip install pygage.

## Introduction

Gene-set analysis (GSA) and Gene set enrichment analysis (GSEA) are essential for robust statistically significant ‘omics results. The resulting analysis from these approaches provides a comprehensive understanding of a biological system, using sets of associated genes to contextualize gene expression and copy number patterns within a phenotype (**Subramanian et al. 2025**). As biological functions are shared by groups of genes, analyzing expression patterns in these groups of genes is more biologically reliable than analyzing the expression of a single gene (**Subramanian et al. 2025, Goeman & Bühlmann, 2007**). While GSA and GSEA are powerful they have major limitations including: 1) irreproducibly with small sample sizes; 2) difficulty with sample sizes with varying experimental designs leading to a lack of consistency; 3) many only consider transcriptional regulation in one direction which fundamentally ignores many signalling pathways that exhibit gene regulation in both directions; and 4) low specificity caused by widespread gene-set overlap (**Maleki et al. 2020**). The Generally Applicable Gene-set Enrichment (GAGE) R implementation addressed all these issues related to GSA and GSEA analysis including improving: 1) sensitivity and specificity; 2) reproducibility across repeated studies/experiments; 3) separation of experimentally perturbed gene sets and canonical pathways, allowing for gene sets to be either coregulated in a single direction or both directions; and 4) - biological relevance of the regulatory mechanisms (**Luo et al. 2009)**. GAGE has been shown to outperform other frequently used GSA methods GSEA and PAGE, and remains a significant advancement in GSA. GAGE R has provided robust analysis to thousands of studies, is highly cited, and continues to have thousands of downloads monthly. GAGE R has also been implemented in a variety of pipelines including for metagenomics (**Figueroa III et al. 2024a**), RNAseq (**Amaral et al. 2018**), and pathway analysis (**Ge et al. 2018)**. However, the R code development is declining and the Python user base is expanding at ∼15 million worldwide, outnumbering R globally (**SlashData, 2022, StackOverflow, 2026)**. While other GSA tools have a python implementation, there is no existing python GSA tool that accounts for different sample sizes and experimental designs. Python is becoming the default coding language and major ecosystem for both single cell RNAseq and bulk RNAseq (**Wolf et al. 2018, Wirshup et al. 2023, Muzellec et al. 2023**). Due to the lack of GSA tools in Python and its growing user and developer base, here we present PyGAGE, a pure Python implementation of GAGE R that is numerically faithful to the R package. PyGAGE displays native differential expression results, universal organism live gene-set retrieval, redundancy groupings, visualizations, and added scaling feature for both shared and HPC environments.

### Implementation

PyGAGE is written completely within Python3, requires no GageR nor any of its dependencies for installation, validation, statistical testing or operation. By default tabular data (i.e., tsv or csv) are parsed using the Polars library (**Vink et al. 2026**). Polars, being in a Rust backend, lowers the parse time and peak memory. PyGAGE uses limitation algorithms developed in our previous tool MerCat2 to reduce visualization output time and generation (**Figueroa III et al. 2024b**). Massively parallel processing software HydraMPP has been implemented within PyGAGE as default to allow parallelization (**Figueroa III et al. 2024c**).

Furthermore, user-controlled configuration within a single directory environment variable instead of a hardcoded path allows for more use across shared and high performance computing environments (HPCs).

### Core Analysis

The core module applies the original GAGE approach in three steps (**Fig 1)**. Step 1 is preparation of the tabular data file followed by formatting, which imputes a per-gene log-fold change for each experiment-control pair under the user provided parameters requested scheme (i.e., paired, unpaired, as.group, or 1-on-group), which is same approach as gagePrep in GAGE R (**Guo et al. 2009)**. Step 2 tests each gene set against background within each comparison using an open array, then applies a two-sample t-test by default, with a one-sample Z-test, or a Kolmogorov-Smirnov test as alternatives. Step 3 combines the p-values per comparison within the gene set into a global p-value for each gene-set. Stouffer’s Z-score (i.e., a method for multiple weighted Z-scores) is the default, with Fisher’s method, and negative log sum gamma meta-test provided by GAGE R provided as alternatives (**Whitlock, 2025**). Standard false discovery rate approach via the Benjamini-Hochberg FDR is then applied based on user reporting per direction or globally (**Benjamini & Hochberg, 1995**). Additional options include a permutation null, control-set background, multi-core execution (n_jobs), effect size reporting, and leading-edge extraction.

**Figure 1.**
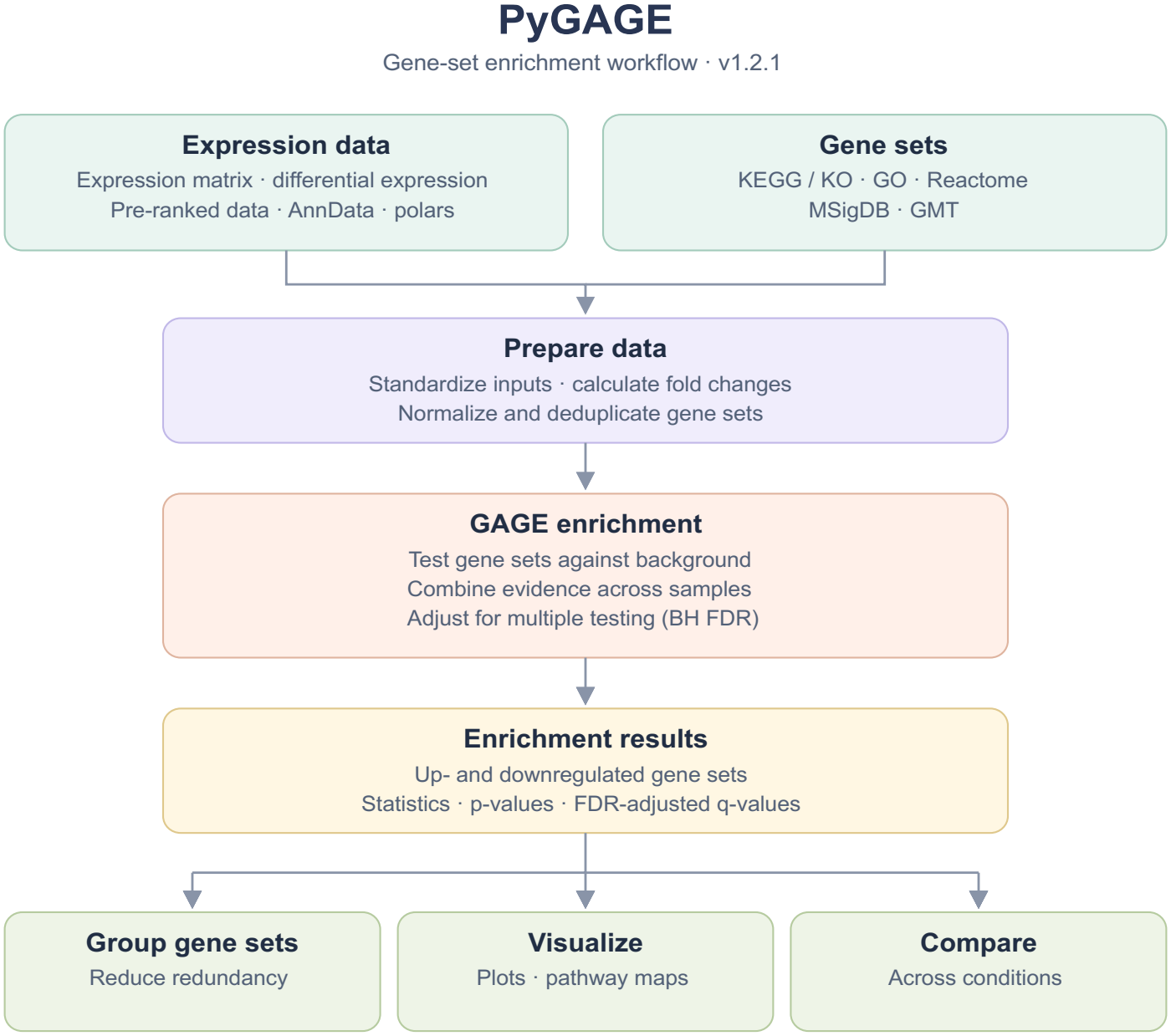
PyGAGE analysis workflow. Expression data and gene sets are loaded, with gene sets retrieved and cached from the KEGG REST API, KEGG Orthology, GO, Reactome and MSigDB. GAGEPreparation computes per-gene fold changes and normalize_gene_sets builds a canonical gene-set registry. The two-level GAGE engine tests each gene set in every sample against the array-wide background (t-test, z-test or KS), combines samples by meta-analysis (Stouffer’s Z by default, or Fisher/gamma), and assigns significance by Benjamini–Hochberg FDR, reported as GAGEResult greater/less tables with leading-edge genes. Results feed redundancy grouping (esset_grp), visualization (bubble, heatmap, GSEA-style running enrichment) and cross-condition comparison (ResultsComparator). The same pipeline runs from the pygage CLI (run · kegg · go · compare) or the Python API, and reproduces GAGE R to machine precision (max |Δ| ≈ 1e^-15^). Colours group stages by role (legend).

The I/O module reads in various tabular in results from raw read counts, DESeq2, edgeR, limma or other gene-set result tables, does a pre-rank into vectors in the fgsea format, AnnData objects, panda or polar dataframes, and raw expression matrices, then normalizes all of them into a single canonical dataframe within Polars (**Robinson et al. 2010, Love et al. 2014, Ritchie et al. 2015, Korotkevich et al. 2021**). Other conversations of gene symbols and Entrez IDs are handled by eg2sym and sym2eg functions within gene_id_utils.py. KEGG (including KEGG Orthology - KO), Gene ontology (GO, Gene Association File - GAF, Open Biomedical Ontologies - OBO), Reactome, and Molecular Signatures Database (MSigDB) gene sets can be loaded effectively into pyGAGE (Ashburner et al. 2000, Liberzon et al. 2015, Kanehisa et al. 2017, Milacic et al. 2024).

Whereas the kegg.gsets function of GAGE R depends on a precompiled species table (i.e., only containing a few model species), PyGAGE queries the KEGG REST API directly and therefore supports any organism with a KEGG organism code, including recently added genomes. As with GAGE R, PyGAGE provides statistical tables with the same columns (gene_set, set_size, stat_mean, p_geomean, p_val, q_val), also including greater than or less than values. Multiple modules for downstream analysis are included in pyGAGE such as redundancy grouping of overlaps, bubble plots, heatmaps, enrichment plots, pathway level analysis, and a results comparator that combines across contrasts. PyGAGE offers end to end analysis via CLI tool for KEGG, GO, and compare between.

### Comparison to GAGE R

We directly compared GAGE R and PyGAGE to understand the reproducibility between the two programs (**Fig 2**). Preprocessing was performed the same on both GAGE R and PyGAGE so only the core statistical computation was compared. The comparison was completed using the TCGA Esophageal Cancer (ESCA) cohort, Illumina HiSeq RNA-seq, obtained from UCSC Xena (**Cancer Genome Atlas Research Network 2017, Goldman et al. 2020**). Two statistical designs were compared: a group-on-group comparison of all primary tumor samples against the adjacent healthy tissue, and a paired comparison across thirteen tumor and normal tissue pairs from the same patient (**Supplemental Table S1**). The R dataset representing a KEGG gene-set object (kegg.gs) that was distributed with GAGE R used for both designs. This was to avoid gene-set definition issues and ensure that gene-set objects were identical between GAGE R and PyGAGE.

**Figure 2.**
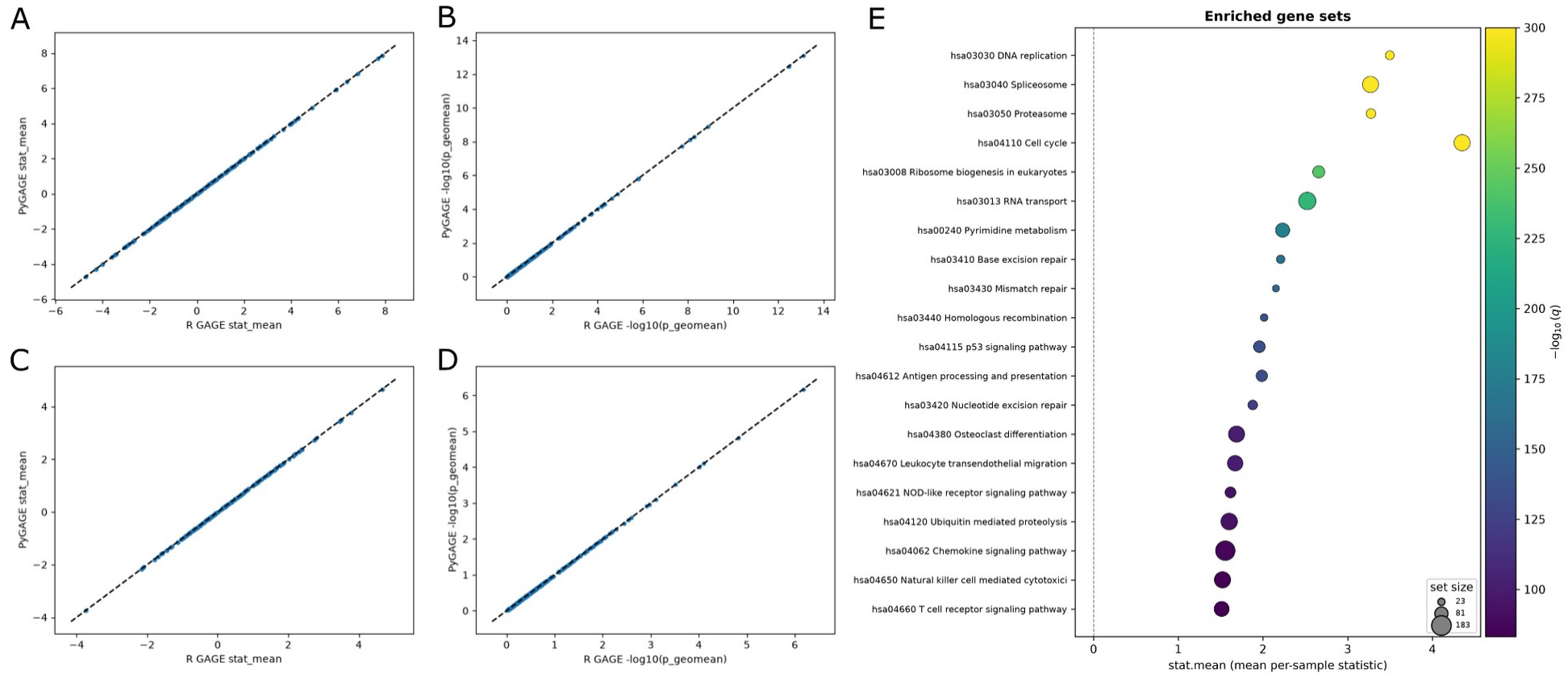
PyGAGE vs. GAGE R comparison. A) Comparison of stat_mean results from as.group analysis of all tumor samples vs all healthy tissue samples. B) Comparison of - log10(p_geomean) results from as.group analysis of all tumor samples vs all healthy tissue samples. C) Comparison of stat_mean results from paired analysis of 13 tumor tissue and healthy tissue pairs. D) Comparison of -log10(p_geomean) results from paired analysis of 13 tumor tissue and healthy tissue pairs. E) Dot plot of the stat_mean and -log10(q) values.

## RESULTS

### Concordance with PyGAGE and GAGE R

Both implementations returned the same result under both designs (**Fig 2**). Per-gene set mean statistics (stat_mean) fell on the identity line in the paired comparison and in the group-on group direct comparison (**Fig 2A & 2C**), as did -log10 (p_geomean) across the full range of significance (**Fig 2B & 2D**). Gene-set ranking was identical, with max absolute difference across all output columns (1 x 10^-15^), at the limit of double precision. The top enriched sets were identical between PyGAGE and GAGE R with DNA replication, splicesome, proteosome, and cell cycle at the top (**Fig 2E)**. These results are consistent with the published ESCA characterization signature of a proliferating solid tumor against healthy tissue (**Cancer Genome Atlas Research Network 2017**). Figure 2E was produced by PyGAGE EnrichmentPlots.bubble_plot() function, which isn’t available as a built-in plot for GAGE R.

### Features unique to pyGAGE

Generally, PyGAGE has a wide range of features that GAGE R doesn’t have. This includes reading differential expression tables from a variety of standard highly cited R packages such as DESeq2, edgeR, and limma. These can be read into PyGAGE natively, without manual reshaping which GAGE R requires. Gene-sets can be fetched live and are version stamped rather than loaded as static objects across any organism with a KEGG identification. Multi-threading is possible using hydraMPP and is shared across HPC environments for scaling. Visualization, redundancy grouping, and cross-contrast comparisons are built in ready to use vs. delegated to multiple other packages. PyGAGE’s API and CLI drive it, so the method can be developed interactively within notebooks, pipelines, or another workflow manager.

## DISCUSSION

PyGAGE provides a light-weight, scalable, faithful, dependency-low implementation of GAGE R for Python’s ever growing biocomputational and statistical genomic packages. Due to the numerical agreement and precision of PyGAGE, it can be effectively substituted into any package currently using GAGE R without hesitation. For Python users, it’s a practical gain to remove R running within a pipeline or tool chain that is mainly Python, offering flexibility and confident reproducible results. Currently, we have removed GAGE R from MetaCerberus exactly for this reason.

GAGE R is decades old, but still answers a critical question that most new tools never cover: which is how to test gene sets with small sample sizes, where designs are paired, or when pathways can be perturbed in both directions at the same time. This is way we rescued and transformed this implementation into PyGAGE as those conditions are common and the norm still in studies, rather than exception to the rule in most. Python will remain the top coding language for a variety of fields such as data science, bioinformatics, and genomic analysis for the near future. Single-cell and multiomic workflows need a reliable, user friendly, and design-aware GSA analysis option natively in Python which has been resolved now with PyGAGE.

## Acknowledgements

We acknowledge University Research Computing and the College of Computing and Informatics at The University of North Carolina at Charlotte for computational and logistical support. We acknowledge that Claude Code was used for debugging, optimization of code, and security vulnerability checks. After using Claude, the authors reviewed and edited the content of the code as needed and take full responsibility of the code. This work was supported by the UNC Charlotte Department of Bioinformatics and Genomics start-up package from the North Carolina Research Campus in Kannapolis, NC.

## Conflicts of interest

The authors declare no conflicts of interest. R.A.W. is the CEO of RAW Molecular Systems (RAW), LLC, but no financial, IP, or other resources from RAW LLC were used or contributed to this study.

## Data availability

The TCGA ESCA expression matrix is available from UCSC Xena (https://xenabrowser.net/). All code is available at www.github.com/raw-lab/pygage.

## FIGURE AND TABLE LEGENDS

**Table 1.** Wall clock time (sec) / peak RAM usage (Kb) used in PyGAGE/GAGE paired and as.group analyses. The mean results were calculated for each.

|  | Pygage as.group | Pygage paired | Gage as.group | Gage paired |
|---|---|---|---|---|
| Run 1 | 2.15 / 382296 | 2.17 / 384676 | 3.57 / 511444 | 3.51 / 429508 |
| Run 2 | 2.16 / 382432 | 2.20 / 385548 | 3.58 / 511272 | 3.51 / 429268 |
| Run 3 | 2.13 / 381580 | 2.17 / 385828 | 3.62 / 511532 | 3.50 / 429452 |
| Run 4 | 2.14 / 382280 | 2.17 / 385804 | 3.57 / 511568 | 3.24 / 429636 |
| Run 5 | 2.16 / 383760 | 2.17 / 385204 | 3.57 / 511456 | 3.39 / 429372 |
| Avg | 2.15 / 382470 | 2.18 / 385412 | 3.58 / 511454 | 3.43 / 429447 |

## Supplemental Tables and Figures

**S1. Statistical design table**.

## Notes

https://github.com/raw-lab/pygage

### Competing Interest Statement

The authors have declared no competing interest.

